# Nuclear BRD2-LC3B operates as a checkpoint for Amyloid-β clearance

**DOI:** 10.64898/2026.12.30.777563

**Authors:** Vikas Singh, Uwe Schaefer, Jessica M Crawley, Bin Zheng, Soundhar Ramasamy, Manindra Bera, Ved P Sharma, Henrik Molina, Ali Shilatifard, Anne Schaefer, Alexander Tarakhovsky

## Abstract

The failure to clear neurotoxic protein species underlies age-associated neurodegeneration, including Alzheimer’s disease and Parkinson’s diseases. Yet, the mechanism that calibrate the clearance of these species remain poorly understood. Here we report an unanticipated nuclear mechanism governing the removal of amyloid-β (Aβ), a trigger of Alzheimer’s disease. We identified BRD2, bromodomain containing protein 2, as a regulator of the clearance of toxic protein species driven by MAP1LC3B (LC3B), a key determinant of autophagy and lysosome-mediated protein clearance. We found that BRD2 binds cellular LC3B in the nucleus. A unique 15-amino-acid sequence in BRD2 serves as the critical molecular determinant of its selective interaction with LC3B and is absent from the closely related BET family proteins BRD3 and BRD4. Importantly, deficiency of BRD2 promotes the release of LC3B into the cytoplasm, followed by acutely enhanced endolysosomal removal of intracellular Aβ(1-42). Together, our findings identify the BRD2-LC3B nuclear axis as previously unrecognized regulatory checkpoint in endolysosomal clearance of neurotoxic protein species, revealing a potential therapeutic target for neurodegenerative diseases.

## MAIN TEXT

The disease state of the cell is frequently associated with the accumulation of misfolded proteins or aggregates in age associated disorders. The scope of aggregate occurrence is critically defined by rate of accumulation vs clearance. Failure of aggregate clearance can cause a progressive neurodegenerative disorder. In Alzheimer’s disease, abnormal accumulation of amyloid-β (Aβ) and tau tangles progressively overwhelms cellular clearance mechanism.^1^ In Parkinson’s disease, α-synuclein aggregates accumulate as Lewy bodies in dopaminergic neurons.^2^ In amyotrophic lateral sclerosis and frontotemporal dementia, TDP-43 and FUS form cytoplasmic inclusions that disrupt neuronal function.^3–5^ Across disease spectrum, the capacity of cells to recognize, engulf, and degrade aggregated material is a critical determinant of disease onset and progression. Identifying the mechanisms that defines the clearance capacity is a central challenge of the cell biology and development of therapeutics.

One of the major processes that contribute to intracellular protein aggregate clearance is autophagy that is governed by LC3B protein.^6,7^ Beyond its established function in canonical autophagy, LC3B participates in noncanonical endolysosomal pathways that promote the clearance of Aβ peptides and aggregates.^8^ These pathways are particularly important in microglia and understanding the mechanism that regulate LC3B activity and subcellular localization may reveal its role in toxic protein/aggregate catabolism. The magnitude of these responses depends directly on the size of the available LC3B pool.^9^ Factors that control LC3B availability are therefore expected to be critical determinants of clearance capacity.^10^ The regulatory mechanisms governing LC3B pool dynamics have been studied almost exclusively in the cytoplasm and at autophagosomes membranes.^11,12^ Paradoxically, nearly 50% of total cellular LC3B pool resides in distinct nuclear compartments, where it localizes to the nucleolus and nucleoplasm and participates in cellular stress responses.^13,14^ Although some mechanism governing the nuclear retention and cytoplasmic release of LC3B have been described, the proteins involved remain poorly defined.^15^ However, the role of nuclear LC3B in the clearance of pathological protein aggregates remains unexplored. We reasoned that the nuclear LC3B pool represents a regulated reservoir and its controlled mobilization could determine the amplitude of the cellular clearance response. Accordingly, nuclear LC3B binding partners might constitute a previously unrecognized regulatory layer linking nuclear signaling to cytoplasmic aggregate disposal. To test this hypothesis, we defined LC3-associated proteins from nucleus.

### The nuclear LC3B interactome identifies BRD2 as a selective LC3B receptor

To determine the nature of LC3B interacting proteins in nuclear extract, we assessed the composition of MYC tagged LC3B immunoprecipitation derived from nuclear extract of HEK293T cells (Fig. 1a). The recovery of known LC3B interacting proteins such as p62, HNRNPK, SAMM50 and several hnRNP family members further supported the validity this approach (Table 1). This analysis identified significantly enriched proteins (Table 1) involved in diverse cellular processes, ranging from ribosome biogenesis to autophagy regulation, including the casein kinase 2 subunits CSNK2A1 and CSNK2B and the HSP70 family member HSPA1B (Fig. 1a, solid green circle).^16–18^ Although these proteins have been associated with the regulation of autophagic processes, they have not been established as direct LC3B-binding partners, raising the possibility that additional proteins mediate their association within nuclear LC3B-containing complexes. Among the most highly enriched LC3B-associated proteins was bromodomain containing protein 2 (BRD2) as the LC3B-associated protein (Fig. 1a, solid purple circle). BRD2 belongs to the bromodomain and extraterminal domain (BET) protein family, comprising BRD2, BRD3, BRD4, and BRDT, which are primarily recognized for their roles in chromatin-associated transcriptional regulation.^19–21^ To independently validate this association, we performed reciprocal immunoprecipitation of FLAG-tagged BRD2 in HEK293T cells (Table 2). LC3B was among the most highly enriched proteins in BRD2-associated complexes, supporting a robust association between the two proteins (Fig. 1b). Comparative analysis of the reciprocal LC3B and BRD2 nuclear interactome further revealed a shared set of proteins, including CSNK2A1, CSNK2B, and HSPA1B (Fig. 1c) found associated with both LC3B and BRD2. Together, these findings identify BRD2 as a prominent component of nuclear LC3B-associated complexes. These findings support our hypothesis that BRD2 may serve as a molecular scaffold linking LC3B to other nuclear-associated proteins and prompted us to investigate its role in the organization and nuclear retention of LC3B-associated complexes.

**Fig. 1:**
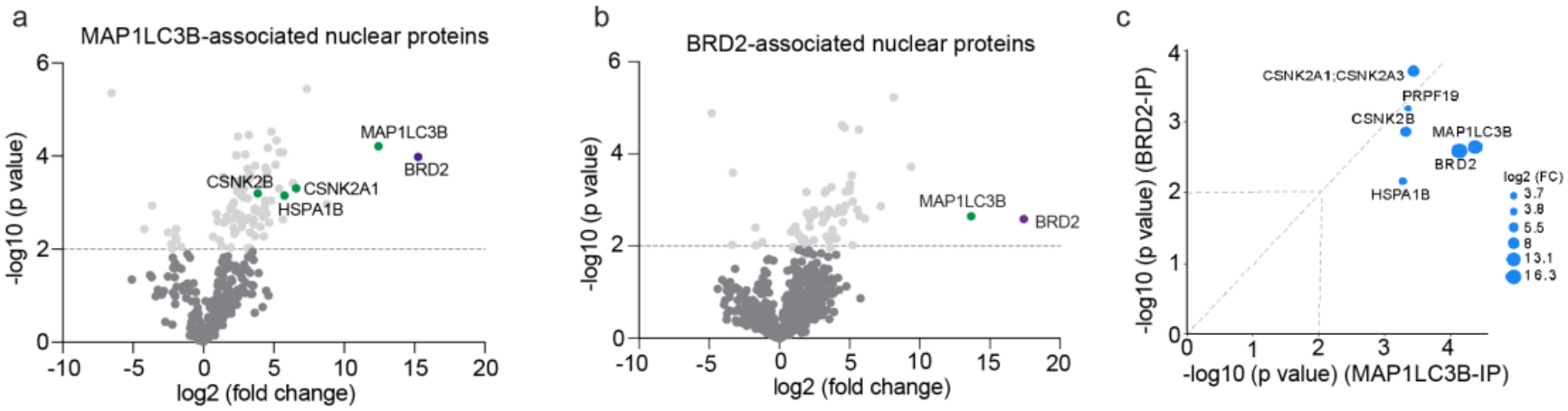
The nuclear MAP1LC3B interactome identifies BRD2 as a selective MAP1LC3B receptor. **(a)** Proteome profiling identifies BRD2 as a prominent binding partner of nuclear MAP1LC3B. Volcano plot of proteins co-precipitating with MYC-tagged MAP1LC3B from nuclear extracts of HEK293T cells, identified by quantitative mass spectrometry. Proteins are plotted by log₂ fold change ≥ 2 (MAP1LC3B-IP versus control IP) against p value ≤ 0.01 (Student’s t-test); the dashed line marks p value (≤ 0.01). Significantly enriched proteins are highlighted by functional class: established LC3B-interacting proteins (green; CSNK2A1/CSNK2A3, CSNK2B, HSPA1B, MAP1LC3B), and BRD2 (purple), the most enriched interactor (log2FC 15.25). In total, 74 proteins were significantly enriched. **(b)** Reciprocal proteomics confirms the BRD2-MAP1LC3B interaction. As in a, Volcano plot of proteins co-precipitating with FLAG-tagged BRD2 from nuclear extracts of HEK293T cells, identified by quantitative mass spectrometry. Proteins are plotted by log₂ fold change ≥ 2 (BRD2-IP versus control IP) against p value ≤ 0.01 (Student’s t-test); the dashed line marks p value (≤ 0.01). MAP1LC3B (green) was the most enriched co-precipitating protein (log2FC 13.67). **(c)** BRD2 and MAP1LC3B define a selectively shared nuclear interaction network. Comparison of enrichment significance (−log10 P value for proteins detected in both the MAP1LC3B-IP (x-axis) and BRD2-IP (y-axis) datasets. The dashed diagonal is the line of identity; dashed lines mark P = 0.01 in each experiment. Dot size reflects log2 fold change. BRD2 and MAP1LC3B are mutually and selectively enriched, whereas the remaining shared interactors (e.g., CSNK2A1/CSNK2A3, CSNK2B, PRPF19, HSPA1B) show limited overlap between the two datasets, consistent with discrete BRD2- and MAP1LC3B-containing nuclear sub-complexes.

### Direct and paralogue-selective binding of LC3B to BRD2 is encoded in an intrinsically disordered region preceding the ET domain

BET protein family members share conserved structural domains and overlapping regulatory functions.^22,23^ Given these similarities, we sought to determine whether LC3B association represents a conserved feature of BET proteins or a selective interaction with BRD2. We therefore examined the ability of BRD2, BRD3 and BRD4 to associate with LC3B. LC3B co-immunoprecipitated selectively with BRD2, whereas BRD3 and BRD4 were not detected in LC3B-IP (Fig. 2a, left panel, Extended Data Fig. 4a). Consistently, reciprocal co-immunoprecipitation recovered LC3B in BRD2-containing proteins but not in those associated with BRD3 and BRD4 (Fig. 2a, right panel, Extended Data Fig. 4a). Together, these findings establish a selective association between LC3B and BRD2 among the BET family proteins. To determine whether the association between BRD2 and LC3B is direct or mediated by additional cellular factors, we performed in vitro binding assays using purified recombinant proteins. BRD2 and LC3B co-immunoprecipitated in the absence of other cellular components, supporting a direct physical interaction (Fig. 2b, Extended Data Fig. 4b). Under identical conditions, neither BRD3 nor BRD4 associated with LC3B, indicating that LC3B binding is a selective property of BRD2 among the BET proteins examined (Fig. 2b, Extended Data Fig. 4b). These finding identify LC3B recognition as a distinct biochemical property of BRD2 that is not shared by its closely related BET family paralogues.

**Fig. 2:**
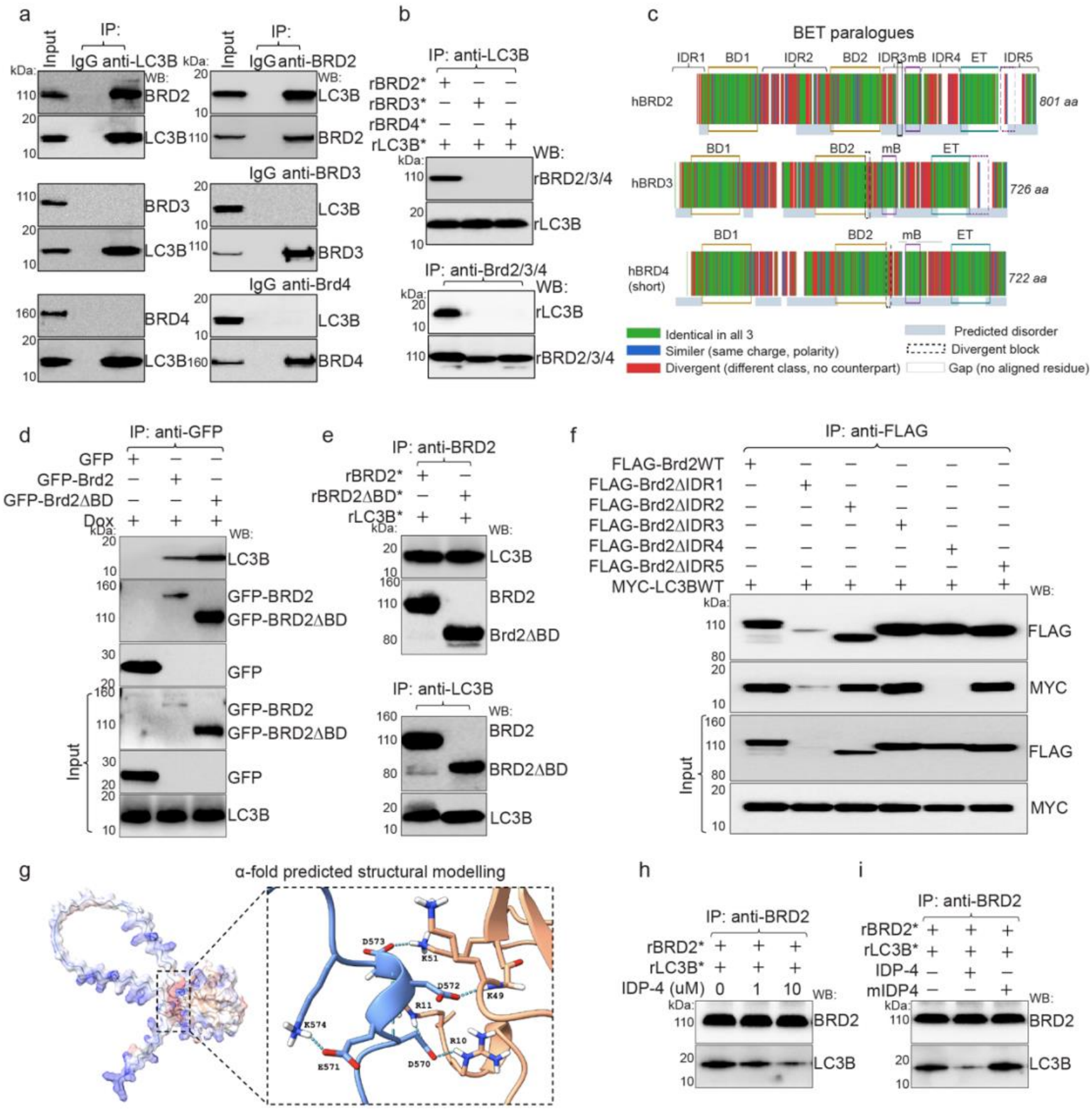
Direct and paralog-selective binding of LC3B to BRD2 is encoded in an intrinsically disordered region preceding the ET domain. (a) Endogenous LC3B selectively binds with BRD2 among BET family protein. Reciprocal endogenous immunoprecipitation of LC3B and BET family members from nuclear extracts. Left, immunoprecipitation (IP) of endogenous LC3B (anti-LC3B) or control IgG followed by immunoblotting (WB) for BRD2, BRD3 and BRD4; LC3B blots show immunoprecipitation efficiency. Right, IP of endogenous BRD2, BRD3 or BRD4 (or control IgG) followed by WB for LC3B; BRD2, BRD3 and BRD4 blots show immunoprecipitation efficiency. LC3B co-precipitates selectively with BRD2 and is absent from BRD3 and BRD4 immunoprecipitants. (b) LC3B binds directly and selectively to BRD2. In vitro binding assays with purified recombinant BRD2, BRD3, BRD4 and LC3B (asterisks denote recombinant proteins). Left, IP of recombinant LC3B followed by WB for recombinant BET proteins. Right, reciprocal IP of recombinant BRD2, BRD3 or BRD4 followed by WB for LC3B. Recombinant BRD2, but not BRD3 or BRD4, co-immunoprecipitants with LC3B, demonstrating direct, BRD2-selective binding. **(c)** BET family proteins contains divergent intrinsically disordered region. Sequence alignment of human BRD2 (801 amino acids), BRD3 (726 amino acids) and BRD4 (short isoform; 722 amino acids). Bromodomain 1 (BD1), bromodomain 2 (BD2), motif B (mB) and ET domains are indicated. Residues are colored by conservation: identical in all three paralogues (green), similar in terms of charge or polarity (blue), divergent with no counterpart (red). Predicted intrinsically disordered regions (dashed underline), divergent blocks (dotted outline) and alignment gaps (white) are marked. The fourth intrinsically disordered region of BRD2 (IDR4; residues 555–632, arrow), immediately preceding the ET domain, lies within a sequence block that is divergent in BRD3 and BRD4, providing a molecular basis for the BRD2-selective LC3B interaction. **(d)** BRD2 bromodomains are dispensable for LC3B binding in cells. Doxycycline (Dox)-induced GFP-BRD2 or bromodomain-deleted GFP-BRD2ΔBD was immunoprecipitated with anti-GFP from cell lysates and immunoblotted for LC3B; GFP blots show immunoprecipitation efficiency and input blots show expression (bottom). Deletion of both bromodomains does not impair LC3B co-immunoprecipitation. **(e)** Bromodomain deletion does not disrupt direct BRD2-LC3B binding. *Top,* IP of recombinant BRD2 or BRD2ΔBD followed by WB for LC3B. *Bottom,* reciprocal IP of recombinant LC3B followed by WB for BRD2 or BRD2ΔBD. **(f)** IDR4 is required for BRD2 interaction with LC3B. FLAG-tagged BRD2 wild-type (WT) or the indicated IDR deletion mutants (ΔIDR1–ΔIDR5) were co-expressed with MYC-LC3B, immunoprecipitated with anti-FLAG and immunoblotted for MYC; FLAG blots show immunoprecipitation efficiency and input blots show expression (bottom). Deletion of IDR4 abolished detectable LC3B association, whereas deletion of IDR1, IDR2, and IDR5 did not. The IDR1 construct could not be evaluated conclusively because of reduced expression. **(g)** AlphaFold based structural modelling predict an IDR4 mediated BRD2-LC3B interface. The IDR4 loop (blue) engages the LC3B surface (orange). Inset, magnified view of the binding interface with predicted contacts between IDR4 residues and LC3B (dashed lines). **(h)** BRD2 IDR4-derived peptide competitively disrupts BRD2-LC3B binding. A wild-type IDR4 peptide competitively disrupts the BRD2–LC3B interaction in vitro. Recombinant BRD2 and LC3B were incubated with increasing concentrations (0, 1, 10 µM) of the wild-type IDR4 peptide (IDP-4), immunoprecipitated with anti-BRD2 and immunoblotted for LC3B; the BRD2 blot shows immunoprecipitation efficiency. The wild-type peptide abolishes LC3B co-immunoprecipitation in a dose-dependent manner. **(i)** Competitive disruption of BRD2-LC3B binding is sequence specific. As in **h**, but with 10 µM mutant IDR4 peptide (mIDP-4) carrying sequence-disrupting substitutions. The mutant peptide has no effect on BRD2–LC3B co-immunoprecipitation, confirming sequence-specific competitive disruption.

The selective interaction of LC3B with BRD2 raised the possibility that binding is mediated by a distinct sequence motif within BRD2 that is absent from its closely related paralogues, BRD3 and BRD4. Although BRD2, BRD3 and BRD4 share a conserved domain organization, their corresponding disordered region exhibits sequence divergence, suggesting a potential molecular basis for the selective recognition of BRD2 by LC3B (Fig. 2c). To define this region of BRD2 mediating LC3B binding, we generated a series of deletion constructs spanning its domain architecture, comprising two bromodomains (BD1 and BD2), motif B, an extraterminal (ET) domain and five intervening intrinsically disordered regions (IDRs) (Fig. 2c). Deletion of both bromodomains did not affect LC3B co-immunoprecipitation in cells (Fig. 2d, Extended Data Fig. 4d), and recombinant BRD2 lacking these domains retained direct binding to LC3B in vitro (Fig. 2e). These findings indicate that LC3B recognition occurs independently of the canonical acetyl-lysine binding domains of BRD2. Systematic deletion analysis has revealed that deletion of IDR4 (residues 555- 632), a diverse sequence, preceding the ET domain, abolishes LC3B co-immunoprecipitation, whereas deletion of IDR2, IDR3 or IDR5 had no detectable effects (Fig. 2f, Extended Data Fig. 4f). Notably, while the remaining IDR deletion construct showed expression levels comparable to wile-type BRD2, IDR1 deletion construct exhibited impaired BRD2 expression, predicting a definitive assessment of its contribution to LC3B binding. Thus, the loss of LC3B association following IDR4 deletion could not be attributed to reduced BRD2 expression. Together, these findings identify IDR4 as a previously uncharacterized region that mediates direct and selective engagement with LC3B and establish that LC3B recognition is independent of bromodomain function.

Many eukaryotic proteins contain intrinsically disordered regions that acquires defined structures upon engagement with their cellular binding partners.^24,25^ AlphaFold-based structural modeling prediction placed IDR4 at the LC3B-binding interface, with a loop within this otherwise disordered region engaging the LC3B surface through multiple predicted contacts (Fig. 2g, left). Notably, a short acidic segment followed by lysine-containing residues within IDR4 was predicted to adopt a more ordered conformation upon LC3B binding, suggesting a disorder-to-order transition associated with complex formation (Fig. 2g, right). To validate this model, we synthesized a 15-amino-acid peptide corresponding to the sequence of this region and tested its ability to compete with full-length BRD2 for LC3B binding in vitro in dose dependent fashion (Fig. 2h, Table 6, Extended Data Fig. 4h). The wild-type peptide abolished co-immunoprecipitation of recombinant LC3B with recombinant BRD2. A mutant peptide carrying sequence-disrupting substitutions of 4 negatively charged amino-acids had no effect (Fig. 2i, Extended Data Fig. 4i). These data confirm that interaction is susceptible to competitive disruption by peptide mimetics, further supporting the predicted structural model and its mode of molecular recognition.

### BRD2 controls the nuclear-cytoplasmic partitioning of LC3B

Having identified BRD2 as a potential molecular scaffold for nuclear LC3B-associated proteins, we next examined whether BRD2 binding with nuclear LC3B control its subcellular localization by retaining it within the nucleus and restricting its availability in the cytoplasm. To test this, we used BV2 microglia-like cells stably expressing doxycycline-inducible BRD2 shRNA. BRD2 deficiency induced a redistribution of LC3B between the nuclear and cytoplasmic compartments. Confocal microscopy revealed an increase in the cytoplasmic fraction of LC3B from approximately 25% to 50% following BRD2 depletion (Fig. 3a). Consistent with these imaging results, immunoblot analysis of nuclear and cytoplasmic fractions from BRD2-deficient cells revealed a marked increase in the LC3B-II/LC3B-I ratio, supporting enhanced functional LC3B lipidation following its cytoplasmic redistribution (Fig. 3b). These observations suggest that BRD2 contributes to the nuclear retention of LC3B, thereby limiting its functional LC3B cytoplasmic availability for lipidation. To confirm whether this regulatory relationship also exists in primary cells, we generated BRD2 deficient bone marrow-derived macrophages (BMDM) and primary microglia from Brd2^fl/fl mice using Tat-Cre-mediated recombination. Loss of BRD2 in both primary macrophages and microglia produced increase in LC3B lipidation, corroborated findings in BV2 cell type (Fig. 3c). To assess LC3B turnover following BRD2 depletion, we treated cells with bafilomycin A1, an inhibitor of lysosomal acidification. Bafilomycin A1 treatment further increased LC3B-II accumulation in BRD2-depleted cells compared with BRD2 depletion alone (Extended Data Fig. 1a), consistent with ongoing lysosomal turnover of lipidated LC3B. Notably, restoration of BRD2 expression in BRD2-depletion cells reversed the enhanced LC3B lipidation (Extended Data Fig. 1b). Importantly, robust and acute degradation of BRD2, but not its closely related paralogues BRD3 or BRD4, using auxin-inducible degron (AID) cell lines (Fig. 3d),^26,27^ or siRNA-mediated knockdown (Extended Data Fig. 1c)revealed that depletion of BRD2, but not the other BET family members BRD3 or BRD4, increased LC3B lipidation. Taken together, these findings suggest BRD2 as a selective regulator of LC3B subcellular distribution and lipidation.

**Fig. 3:**
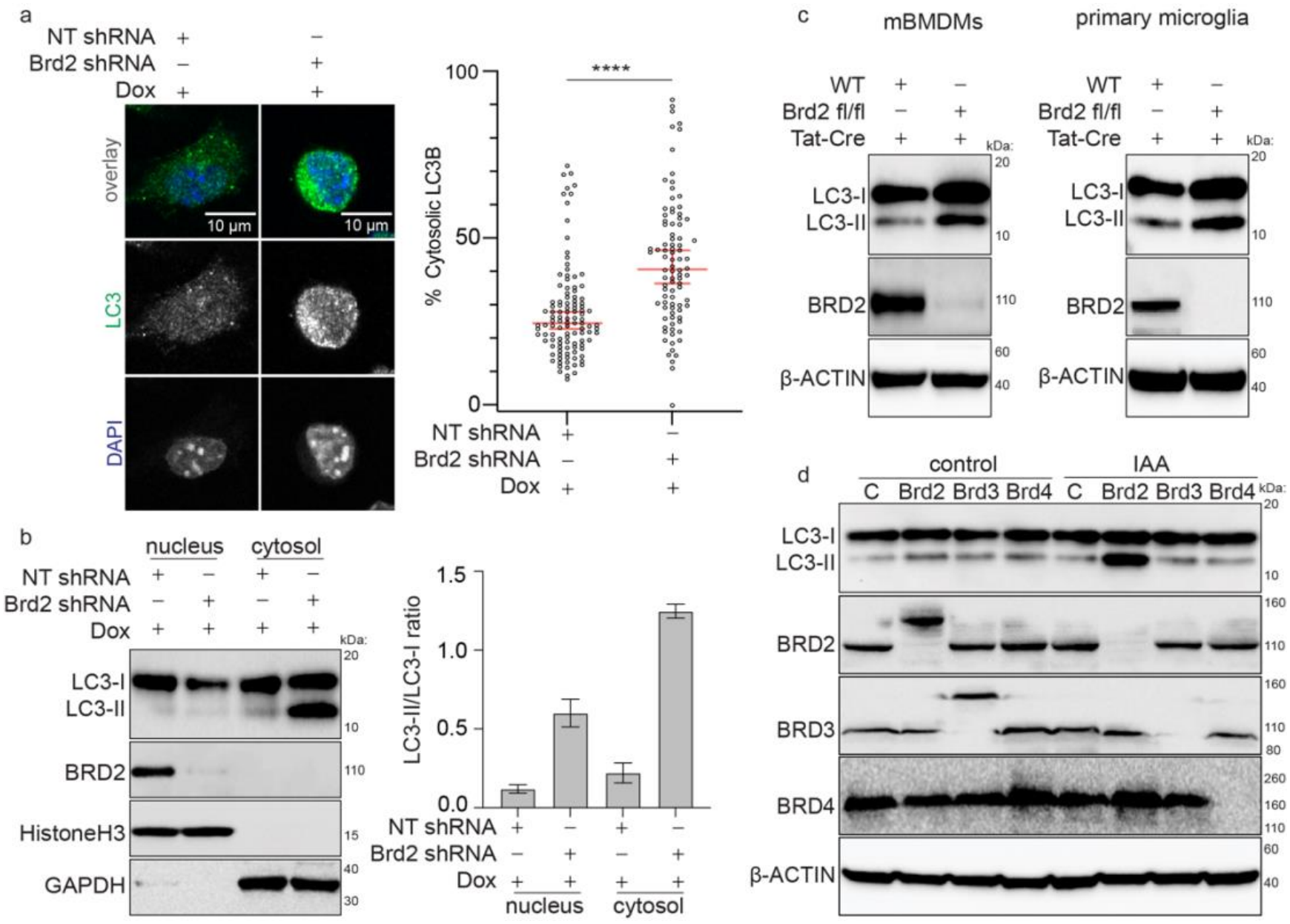
BRD2 controls the nuclear-cytoplasmic partitioning of LC3B. **(a)** BRD2 depletion shifts LC3 from the nucleus to the cytoplasm at single-cell resolution. Left, representative confocal micrographs of LC3B (green) and DAPI-stained nuclei (blue) in BV2 cells expressing Dox-inducible NT shRNA or Brd2 shRNA. Scale bars, 10 µm. Right, quantification of the percentage of cytosolic LC3 per cell; red lines indicate the median, and error bars the 95% confidence interval. ****P < 0.0001 (Mann-Whitney test; n=201). **(b)** BRD2 depletion increases LC3B lipidation in the cytosol. Left, immunoblot of nuclear and cytosolic fractions from BV2 microglia-like cells expressing doxycycline (Dox)-inducible non-targeting (NT) shRNA or Brd2 shRNA, blotted for LC3-I/LC3-II, BRD2, histone H3 (nuclear fraction marker) and GAPDH (cytosolic fraction marker). Right, quantification of the LC3-II/LC3-I ratio in nuclear and cytosolic fractions. Data are mean ± s.e.m.; n = 3. **(c)** Genetic deletion of Brd2 increases LC3B lipidation in primary myeloid cells. Immunoblot of LC3-I/LC3-II, BRD2 and β-actin in bone marrow-derived macrophages (mBMDMs; left) and primary microglia (right) from wild-type (WT) or *Brd2*^fl/fl^ mice, confirming that BRD2 loss recapitulates the increased LC3B lipidation observed in BV2 cells. **(d)** Acute degradation of BRD2, but not BRD3 or BRD4, increases LC3B lipidation. Immunoblot of LC3-I/LC3-II, BRD2, BRD3, BRD4 and β-actin in auxin-inducible degron (AID) DLD-1 cell lines treated with vehicle (control) or indole-3-acetic acid (IAA) to acutely degrade BRD2, BRD3 or BRD4; C denotes the parental control line. Acute BRD2 degradation, but not BRD3 or BRD4 degradation, increases LC3B lipidation, indicating that regulation of LC3B lipidation is selectively associated with BRD2 among BET family proteins.

### BRD2 loss drives non canonical LC3B lipidation independently of canonical autophagy initiation

To characterize the mechanism of how BRD2 loss increases cytoplasmic LC3B-II, we systematically investigated the pathways involved in LC3B lipidation. LC3B lipidation occurs on both double-membrane autophagosomes during canonical autophagy in response to nutrient deprivation and single-membrane endolysosomal compartments through noncanonical pathways following external or internal stimuli.^28,29^ Although these processes share several components of the LC3 conjugation machinery, they differ in their upstream regulatory requirements.^30^ To determine which pathway mediates LC3B lipidation following BRD2 depletion, we examined the involvement of key regulators of canonical and noncanonical autophagy.^31,32^ Notably, although BRD2 loss increased LC3B lipidation, similar to the effects of starvation or mTOR inhibition, phosphorylation of p70 S6 kinase (p70S6K), a downstream marker of mTORC1 activity,^33^ remained unchanged. By contrast, starvation or pharmacological inhibition of mTOR with Torin1 markedly reduced p70S6K phosphorylation (Fig. 4a). These findings suggest that BRD2 depletion promotes LC3B lipidation without suppressing mTORC1 signaling. Consistent with a mechanism distinct from canonical autophagy induction, neither starvation nor Torin1 treatment altered the BRD2-LC3B interaction (Fig. 4e, Extended Data Fig. 5). Furthermore, depletion of ULK1 or FIP200, essential component of the canonical autophagy initiation machinery,^34,35^ did not impair BRD2 depletion-induced LC3B lipidation (Fig. 4b-c). In contrast, siRNA-mediated depletion of ATG16L1, a core component of the LC3 lipidation machinery required for conjugation to single-membrane compartments,^36^ suppressed LC3B lipidation following BRD2 loss (Fig. 4d). Together, these findings indicate that BRD2 sequesters a nuclear pool of LC3B, thereby limiting its availability for non-canonical autophagy pathways.

**Fig. 4:**
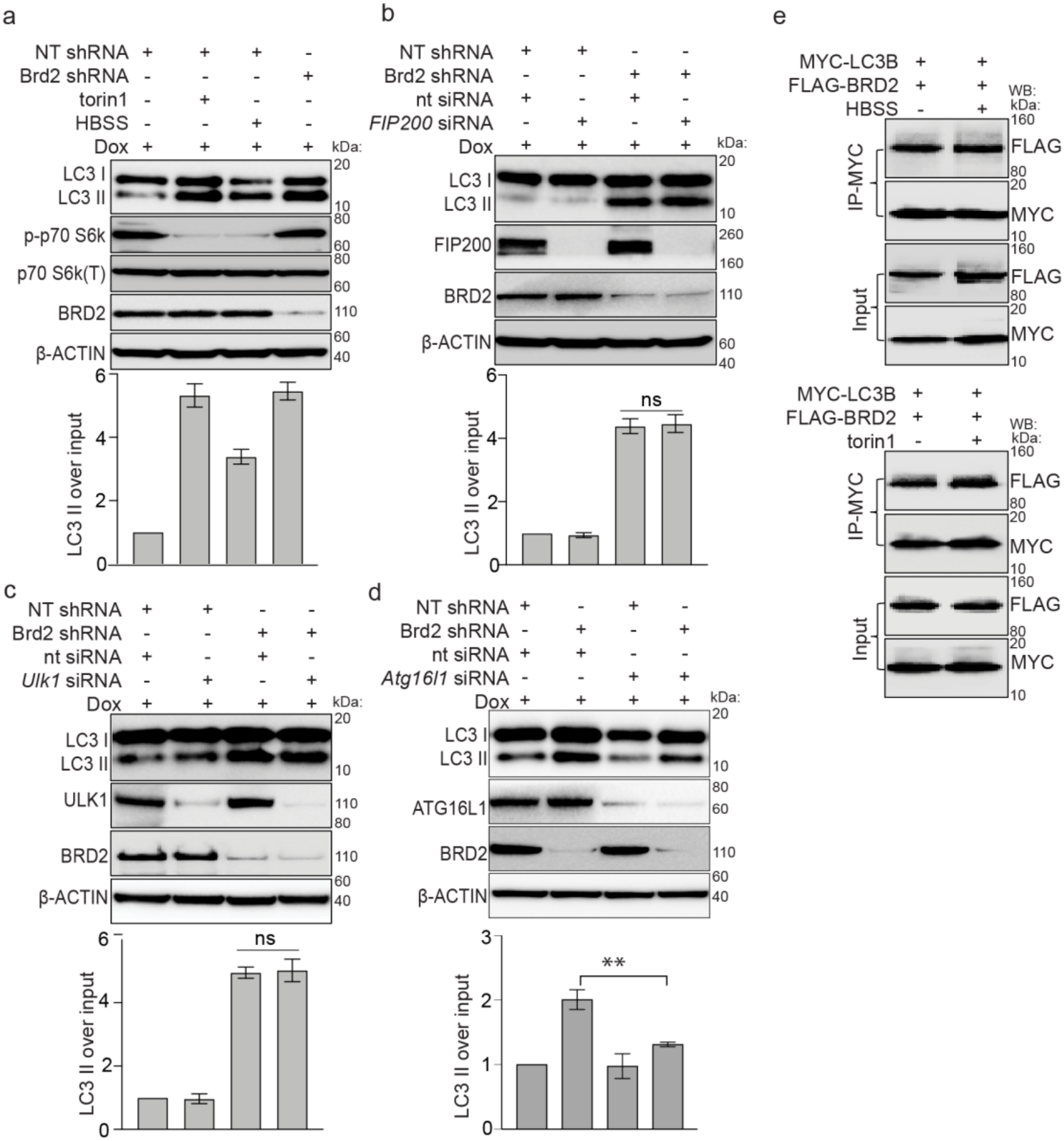
BRD2 loss drives non-canonical LC3B lipidation on endolysosomal membranes independently of canonical autophagy initiation. **(a)** BRD2 depletion increases LC3-II independently of mTOR suppression. Top, immunoblot of LC3-I/LC3-II, phospho-p70 S6 kinase (p-p70 S6K), total p70 S6K (p70 S6K(T)), BRD2 and β-actin in BV2 cells expressing doxycycline (Dox)-inducible non-targeting (NT) shRNA or Brd2 shRNA, treated with torin1 or starved in HBSS as indicated. Bottom, quantification of LC3-II relative to input. BRD2 depletion increases LC3-II to a magnitude comparable to pharmacological mTOR inhibition or nutrient deprivation, while p-p70 S6K phosphorylation remains unchanged, demonstrating that the LC3-II increase occurs independently of mTOR suppression and without engagement of the canonical starvation–autophagy axis. Data are mean ± s.e.m.; n =3. **(b)** FIP200 is dispensable for the BRD2 loss-induced LC3-II increase. Top, immunoblot of LC3-I/LC3-II, FIP200, BRD2 and β-actin in BV2 cells expressing Dox-inducible NT shRNA or Brd2 shRNA, transfected with non-targeting (nt) siRNA or FIP200 siRNA. Bottom, quantification of LC3-II relative to input. Depletion of FIP200 does not attenuate the LC3-II increase caused by BRD2 loss (ns, one-way ANOVA). Data are mean ± s.e.m.; n = 3. **(c)** ULK1 is dispensable for the BRD2 loss-induced LC3-II increase. As in b, but with Ulk1 siRNA; immunoblot of LC3-I/ LC3-II, ULK1, BRD2 and β-actin (top) and quantification of LC3-II relative to input (bottom). Depletion of ULK1 does not attenuate the LC3-II increase caused by BRD2 loss (ns, one-way ANOVA). Data are mean ± s.e.m.; n = 3. **(d)** ATG16L1 is required for the BRD2 loss-induced LC3-II increase. Top, immunoblot of LC3-I/LC3-II, BRD2, ATG16L1 and β-actin in BV2 cells expressing Dox-inducible NT shRNA or Brd2 shRNA, transfected with non-targeting (nt) siRNA or Atg16l1 siRNA. Bottom, quantification of LC3-II relative to input. Depletion of ATG16L1 significantly suppresses the LC3-II increase caused by BRD2 loss (**P < 0.01; one-way ANOVA). FIP200-independence, ULK1-independence and ATG16L1-dependence together constitute the defining mechanistic signature of non-canonical LC3B lipidation. Data are mean ± s.e.m.; n = 3. **(e)** The nuclear BRD2–LC3B interaction is maintained under canonical autophagy-inducing conditions. Cells co-expressing MYC-LC3B and FLAG-BRD2 were starved in HBSS (top) or treated with torin1 (bottom). Immunoprecipitation (IP) with anti-MYC followed by immunoblotting (WB) for FLAG and MYC; input blots show expression. The BRD2–LC3B interaction is not disrupted by mTOR inhibition or nutrient deprivation, placing the nuclear complex upstream of, rather than responsive to, canonical autophagy induction.

Despite the pronounced increase in LC3B lipidation following BRD2 depletion, transcriptomic analysis revealed only modest changes in gene expression, with no significant enrichment of pathways associated with canonical or non-canonical autophagy (Extended Data Fig. 2, Table 3). These finding suggest that BRD2 regulates LC3B lipidation primarily through mechanism independent of broad transcriptional changes. Although BET family proteins are widely recognized for their transcriptional regulatory functions,^37^ BRD2 differs from BRD4, which facilitates transcriptional elongation through recruitment of P-TEFb by its unique C-terminal domain.^38^ Previous studies have also demonstrated a transcription-independent role for BRD2 in higher-order chromatin organization.^39^ Consistent with these observations, our findings suggest that BRD2 may regulate LC3B through a distinct, non-transcriptional mechanism involving nuclear retention and control of its cytoplasmic availability. Nevertheless, we cannot exclude secondary transcriptional adaptations arising from altered LC3B compartmentalization and endolysosomal activity, potentially reflecting compensatory feedback mechanisms. Together, our observations support a model in which BRD2 regulates noncanonical LC3B lipidation primarily through its nuclear sequestration.

### BRD2 loss promotes clearance of neurotoxic protein species and mitigates cytotoxicity

LC3 conjugation to single-membrane compartment has been implicated in the endolysosomal clearance of protein aggregates.^40,41^ Having established that BRD2 regulates nuclear LC3B availability and its non-canonical lipidation, we next investigated the role of BRD2 in the clearance of toxic protein species and protection against their associated cytotoxicity. We focused on two neurotoxic species: amyloid-β (1-42) (Aβ42), whose oligomeric assemblies impair synaptic function and promote neuronal toxicity in Alzheimer’s disease,^42,43^ and poly(proline-arginine) dipeptide repeats (PR20), associated with *C9ORF72*-linked amyotrophic lateral sclerosis (ALS) and frontotemporal dementia (FTD), which disrupt RNA biogenesis and proteostasis.^44,45^ We first established concentration-dependent cytotoxicity profiles for Aβ42 in BV2 microglial cells and PR20 in SH-SY5Y neuroblastoma cells. Exposure to 2µM Aβ42 resulted in more than 50% cell death in BV2 cells, whereas 20 µM PR20 induced more than 90% cell death in SH-SY5Y cells after 24 h, establishing concentrations for subsequent experiments (Fig. 5a, d). Notably, BRD2 depletion markedly attenuated Aβ42 and PR20 induced cell death in their respective cellular models (Fig. 5b, e). To investigate the mechanism underlying this protective effect, we next assessed the intracellular clearance of these toxic species. Strikingly, BRD2 loss enhanced Aβ42 clearance in BV2 cells and PR20 clearance in SH-SY5Y cells (Fig. 5c, f), suggesting that accelerated removal of these neurotoxic species contributes to the observed protection against cell death. Together, these findings identify BRD2 as a regulator of cellular responses to proteotoxic stress, with its depletion promoting the clearance of distinct disease-associated protein species and mitigating their cytotoxic effects.

**Fig. 5:**
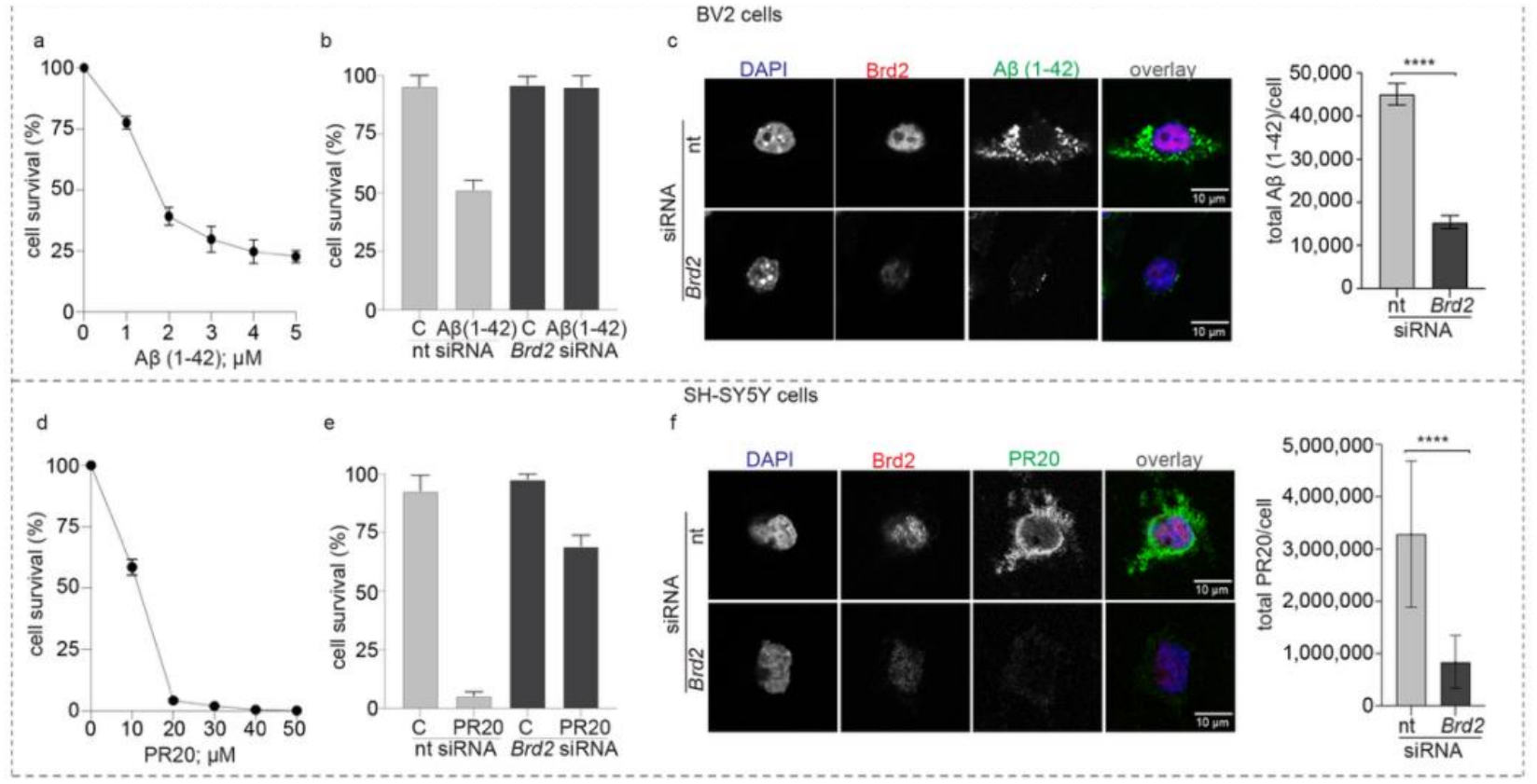
BRD2 depletion enhances neurotoxic protein species clearance and attenuates cytotoxicity. **(a)** Concentration-dependent cytotoxicity of Aβ42 in BV2 microglial cells following treatment with increasing concentration of Aβ42 (0-5 µM) for 24 h. **(b)** BRD2 depletion attenuates Aβ42-induced cytotoxicity. BV2 cells were transfected with non-targeting (NT) or *Brd2*-specific siRNA, followed by treatment with Aβ42 (2 µM) for 24h. cell survival was assessed using trypan blue staining in untreated control (C) and Aβ42-treated cells. **(c)** BRD2 depletion reduces intracellular Aβ42 accumulation in BV2 cells. Representative confocal images of Aβ42 (green), BRD2 (red) and DAPI-stained nuclei (blue) in BV2 cells transfected with non-targeting (nt) siRNA or *Brd2* siRNA (left) with quantification of total intracellular Aβ42 fluorescence per cell (right) from **a**. **(d)** Concentration-dependent cytotoxicity of poly(proline-arginine) dipeptide repeats (PR20) in SH-SY5Y neuroblastoma cells following treatment with increasing concentration of PR20 (0-50 µM) for 24 h. **(e)** BRD2 depletion protects SH-SY5Y cells against PR20-induced cytotoxicity. Cells were transfected with non-targeting (NT) or *Brd2*-specific siRNA, followed by treatment with PR20 (20 µM) for 24h. Cell survival was assessed using trypan blue staining in untreated control (C) and PR20-treated cells. **(f)** BRD2 depletion reduces intracellular PR20 accumulation in SH-SY5Y cells. Representative confocal images of PR20 (green), BRD2 (red) and DAPI-stained nuclei (blue) in SH-SY5Y cells transfected with non-targeting (nt) siRNA or *Brd2* siRNA (left) with quantification of total intracellular PR20 fluorescence per cell (right) from **f**. Scale bars, 10 µM **(c, f).** Data are mean ± s.e.m.; *n* = 80 cells per condition were analyzed across three independent biological experiments. **\*\*\*\****P* < 0.0001; Mann-Whitney test.

### BRD2-mediated nuclear retention of LC3B limits endolysosomal Aβ42 clearance

Given the central role of microglia in maintaining neuronal homeostasis and clearing amyloid-β deposits,^46,47^ we next focused on Aβ42 clearance to further investigate the physiological relevance of BRD2 in Alzheimer’s disease. We found that primary microglia isolated from *Brd2* floxed (*Brd2^fl/fl^*) mice, in which BRD2 was genetically depleted using Tat-Cre recombinase, showed reduced intracellular Aβ42 accumulation compared with control cells (Fig. 6a, b). Notably, inhibition of lysosomal function with bafilomycin A1 abolished this reduction, resulting in increased intracellular Aβ42 accumulation in BRD2-deficient microglia (Fig. 6c). Consistent with this interpretation, Aβ42 was undetectable in the culture supernatant of both control and BRD2-depleted cells (Extended Data Fig. 3b), suggesting that the reduced intracellular accumulation was unlikely to result from increased extracellular release and was instead consistent with lysosomal degradation. To define the molecular machinery underlying this process, we examined the requirement for key components of canonical and noncanonical autophagy. Depletion of either LC3B or ATG5 abolishes the enhanced Aβ clearance observed following BRD2 loss, establishing a requirement for LC3B and its conjugation machinery (Fig. 6d, Extended Data Fig. 3c). In contrast, depletion of ULK1 or FIP200, essential component of the canonical autophagy initiation complex, did not impair BRD2 depletion-induced Aβ clearance (Fig. 6e, Extended Data Fig. 3d). These findings suggest that BRD2 regulates Aβ clearance through an LC3B-dependent pathway that operates independently of canonical autophagy initiation.

**Fig. 6:**
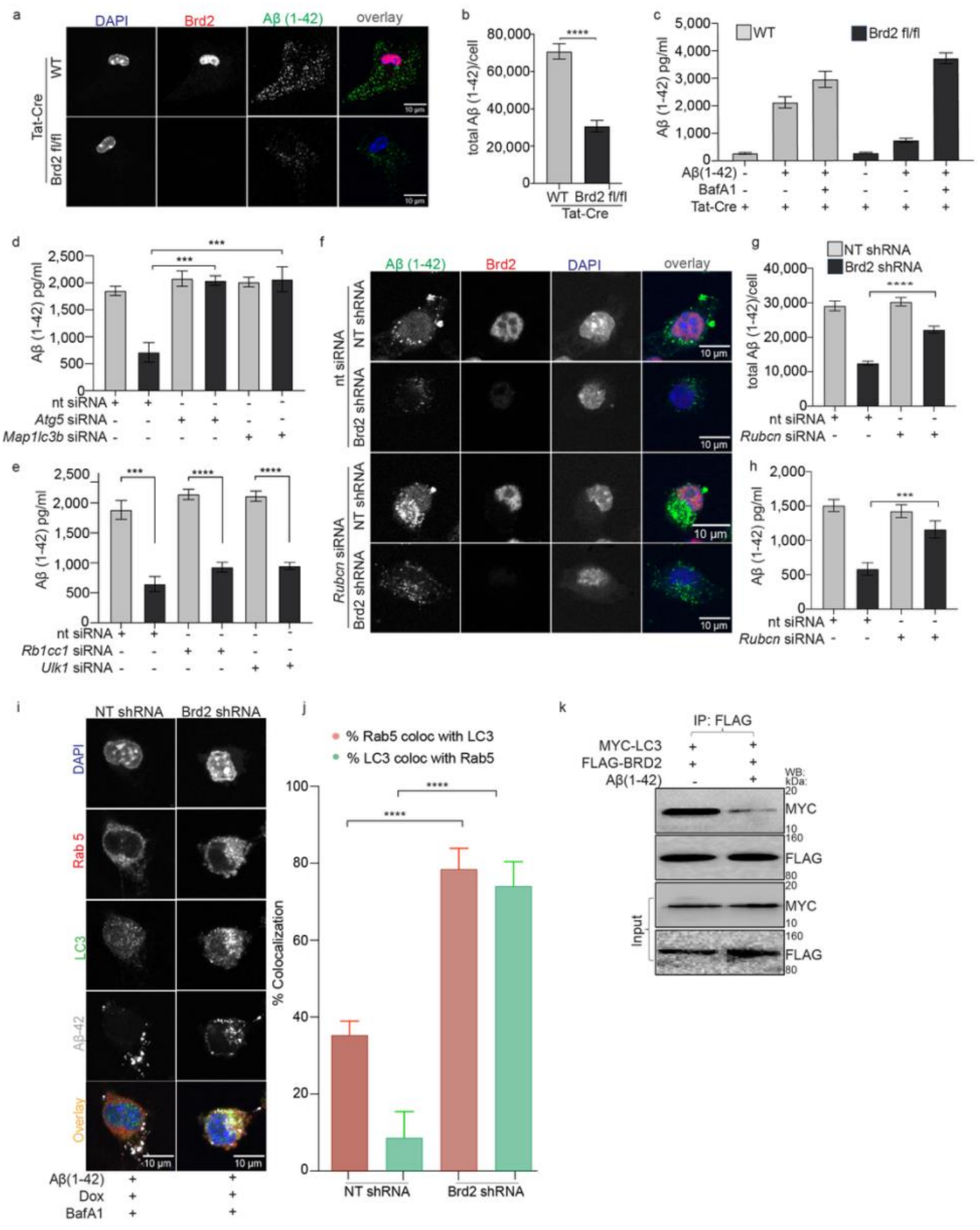
Disruption of the nuclear BRD2–LC3B complex licenses non-canonical autophagic clearance of Aβ42. **(a, b)** BRD2 depletion reduces intracellular Aβ42 accumulation in primary microglia. Representative confocal images **(a)** and quantification **(b)** of intracellular Aβ42 in primary microglia derived from wile-type (WT) and *Brd2*^fl/fl^ mice following treatment with 1µM Tat-Cre for 24 h. BRD2 is shown in red, Aβ42 in green and nuclei in blue (DAPI). Scale bars, 10 µM. Quantification in **b** represents total intracellular amyloid-β (1-42) fluorescence intensity per cell. Data are mean ± s.e.m.; *n* = 650 cells per condition were analyzed across three independent biological experiments. **\*\*\*\****P* < 0.0001; Mann-Whitney test. **(c)** Lysosomal blockade traps amyloid-β in BRD2-depleted cells. ELISA quantification of intracellular Aβ42 (pg/ml) in primary microglia derived from wile-type (WT) and *Brd2*^fl/fl^ mice following treatment with 1µM Tat-Cre for 24 h **(c)**, following amyloid-β (1-42) exposure and subsequent incubation in the presence or absence of the 100 nM bafilomycin A1 (BafA1). Data are mean ± s.e.m.; *n* = 3. **(d)** Aβ42 clearance requires the core ATG8 lipidation machinery. ELISA quantification of intracellular Aβ42 (pg/ml) in BV2 cells transfected with the indicated combinations of non-targeting (nt) siRNA, *Brd2* siRNA, *Atg5* siRNA and *Map1lc3b* siRNA. Knockdown of ATG5 or MAP1LC3B each block BRD2-loss-induced amyloid-β (1-42) clearance, confirming that the mechanism requires the core ATG8 lipidation machinery and LC3B itself. Data are mean ± s.e.m.; *n* = 3 **\*\*\****P* < 0.001; one-way ANOVA. **(e)** Canonical autophagy initiators are dispensable for Aβ42 clearance. ELISA quantification of intracellular Aβ42 (pg/ml) in BV2 cells transfected with the indicated combinations of non-targeting (nt) siRNA, *Brd2* siRNA, *Rb1cc1* (FIP200) siRNA and *Ulk1* siRNA. Depletion of FIP200 or ULK1 does not rescue Aβ42 accumulation, indicating that clearance proceeds through non-canonical rather than canonical autophagy. Data are mean ± s.e.m.; *n*=3. **\*\*\****P* <0.001, **\*\*\*\****P* < 0.0001; one-way ANOVA. **(f-h)** RUBICON is required for Aβ42 clearance in BRD2-deficient cells. **(f)** Representative confocal micrographs of Aβ42 (green), BRD2 (red) and DAPI-stained nuclei (blue) in BV2 cells expressing non-targeting (NT) shRNA or *Brd2* shRNA, transfected with non-targeting (nt) siRNA or *Rubcn* (RUBICON) siRNA. Scale bars, 10 µm. **(g)** Quantification of total intracellular Aβ42 fluorescence per cell from **f**. Depletion of RUBICON significantly restores intracellular Aβ42 in BRD2-deficient cells, indicating that RUBICON promotes amyloid-β clearance in BRD2-depleted cells. Data are mean ± s.e.m.; *n* = 251 cells per condition were analyzed across three independent biological experiments. **\*\*\*\****P* < 0.0001; one-way ANOVA. **(h)** ELISA quantification of intracellular Aβ42 in BV2 cells expressing NT or *Brd2*-targeting shRNA following transfection with nt or *Rubcn*-targeting siRNA. RUBICON depletion reverses the reduction in intracellular amyloid-β (1-42) associated with BRD2 depletion. **(i, j)** BRD2 depletion enhances LC3 co-localization with Rab5-positive puncta. **(i)** representative confocal images of DAPI (blue), Rab5 (red), LC3 (green) and Aβ42 (grey), with overlays, in BV2 cells expressing Dox-inducible non-targeting (NT) shRNA or Brd2 shRNA, treated with amyloid-β (1-42) and 100 nM bafilomycin A1 (BafA1). Scale bars, 10 µm. **(j)** quantification of colocalization: Rab5-positive puncta colocalized with LC3 (red) and LC3 colocalized with Rab5-positive structures (green); horizontal lines indicate the median. n=56 cells per condition were analyzed across three independent biological experiments. ****P < 0.0001; two-way ANOVA. **(k)** Microglial activation signals dissociate BRD2 from LC3B. Co-immunoprecipitation analysis of the BRD2-LC3 interaction in cells co-expressing MYC-LC3B and FLAG-BRD2, with or without Aβ42 treatment. FLAG-BRD2 was immunoprecipitated using anti-FLAG antibody, followed by immunoblotting for MYC-LC3B and FLAG-BRD2. Input immunoblots show protein expression. C, untreated control. Co-immunoprecipitation of LC3B with BRD2 is strongly reduced by Aβ42 despite equivalent recovery of BRD2, indicating that the nuclear complex is dynamically regulated rather than constitutively stable and that physiologically relevant microglial activation signals converge on this complex to release LC3B for cytoplasmic deployment.

To further established the involvement of noncanonical LC3 lipidation, we examined the requirement for RUBICON (RUBCN), a key regulator of LC3 conjugation to single-membrane compartments.^48^ Remarkably, siRNA-mediated depletion of RUBICON significantly reversed the reduction in intracellular Aβ observed following BRD2 loss, implicating RUBICON-dependent endosomal processes in Aβ clearance (Fig. 6f-h, Extended Data Fig. 3f). We next investigated whether the enhanced LC3 lipidation following BRD2 depletion was associated with early endosome, using Rab5 as an early endosome marker. Under conditions of lysosomal inhibition, BRD2-deficient cells exhibited markedly increased LC3B colocalization with RAB5-positive structures, reaching approximately 70%, suggesting enhanced recruitment of LC3B to early endosomal compartments (Fig. 6i, j). Together with the requirement for ATG5 and dispensability of ULK1-FIP200, support the involvement of noncanonical LC3B lipidation in BRD2-regulated Aβ clearance.

Having established that BRD2 restricts LC3B-dependent endolysosomal Aβ clearance, we next asked whether Aβ exposure itself influences the BRD2-LC3B interaction. Interestingly, Aβ treatment reduced the association between BRD2 and LC3B (Fig. 6k, Extended Data Fig. 3g), suggesting that this nuclear complex is dynamically regulated in response to extracellular Aβ. This observation raises the possibility that Aβ exposure triggers the release of LC3B from BRD2-associated nuclear complexes, potentially increasing its availability for cytoplasmic lipidation and engagement with endolysosomal compartments. Collectively, these findings identify BRD2 as a negative regulator of noncanonical endolysosomal Aβ clearance in microglia via LC3B nuclear sequestration and support a model in which BRD2-mediated nuclear retention governs LC3B availability for cytoplasmic lipidation. Disruption of this regulatory interaction may therefore facilitate LC3B engagement with ATG5-ATG16L1 axis and RUBICON-dependent endolysosomal pathways, promoting Aβ clearance independent of canonical autophagy initiation.

## DISCUSSION

Our study identifies a previously unrecognized non-canonical function of BRD2 as a nuclear gatekeeper of LC3B, linking its subcellular compartmentalization to the endolysosomal clearance of Aβ42 in microglia. Emerging evidences implicating BRD2 in protein aggregation-associated neurodegenerative disorders, including Parkinson’s and amyotrophic lateral sclerosis (ALS),^49,50^ provided further motivation to investigate its role in the organization and nuclear retention of LC3B-associated complexes. We demonstrate that BRD2 retains a pool of LC3B within the nucleus, thereby restricting its cytoplasmic availability for membrane lipidation and engagement with endolysosomal compartments. Disruption of this interaction promotes LC3B redistribution and lipidation, enhancing Aβ42 clearance through a pathway that operates independently of the ULK1-FIP200 initiation machinery required for canonical autophagy. Instead, this process depends on ATG16L1 and RUBCN, consistent with noncanonical LC3 conjugation to endolysosomal compartments. Together, these findings establish nuclear LC3B availability as an important regulatory determinant of aggregate clearance and reveal a previously unappreciated connection between nuclear protein interactions and cytoplasmic degradative pathways.

The independence of this pathway from canonical autophagy has potentially important implications for cellular homeostasis. Unlike conventional autophagy, which requires the coordinated assembly of autophagosomes,^7^ BRD2-dependent regulation of LC3B facilitates its recruitment to pre-existing endosomal compartments. This mechanism may provide an alternative means of enhancing aggregate clearance without activating the canonical autophagy initiation machinery. Such a pathway could be particularly relevant in ageing microglia and neurons, where metabolic dysfunction and impaired degradative capacity contribute to the progressive accumulation of pathological protein aggregates. Although it remains unclear that whether this mechanism offers an energetic advantage over canonical autophagy, its independence from ULK1-mediated initiation suggests an additional regulatory route through which cells may adjust their degradative response to proteotoxic stress.

Intriguingly, the connection between BRD2 and endosomal trafficking provides a new perspective on an observation dating back more than three decades. BRD2 was originally identified as *really interesting new gene 3* (RING3) within the major histocompatibility complex (MHC) class II region of chromosome 6p21.3, in proximity to genes involved in endosomal antigen processing and presentation.^51,52^ Despite this genomic association, BRD2 has predominantly been characterized as a chromatin-associated transcriptional regulator,^53,54^ with no established direct role in MHC class II antigen presentation. Our finding reveals an unexpected functional connection between BRD2 and LC3B-associated endosome pathway. Given the established involvement of LC3 conjugation in antigen processing and presentation,^55,56^ the BRD2-LC3B axis raises the possibility that BRD2 may also influence broader aspects of immune-cell endolysosomal homeostasis. Although its genomic proximity to antigen-presentation machinery does not establish a direct role in this process, our findings provide a new framework for investigation the broader immunological functions of BRD2.

Beyond its mechanistic significance, the identification of BRD2 as a regulator of nuclear LC3B availability presents a potential therapeutic opportunity. We identify a discrete 15-amino-acid sequence within the intrinsically disordered region of BRD2 that mediates LC3B binding. The absence of this sequence from the closely related BET family members BRD3 and BRD4, together with demonstrated that peptide mimetics can competitively disrupt the BRD2-LC3B interaction, provides proof of principle for selectively targeting this protein-protein interaction. Such an approach could offer a means of enhancing LC3B-dependent clearance without broadly inhibiting BRD2 or altering its established bromodomain-associated function. This strategy may be particularly relevant to Alzheimer’s disease, in which impaired microglia processing of Aβ and dysregulated interactions with amyloid deposits contribute to disease pathology. Importantly, enhanced intracellular Aβ clearance does not necessarily translate into reduced total amyloid plaque burden, as microglia can also influence plaque organization, compaction and distribution of potential neurotoxic Aβ species.^47,57,58^ Whether selective disruption of BRD2-LC3B interaction improve this aspect of amyloid pathology and preserve neuronal function in vivo remains to be determined. Furthermore, our observation of enhanced PR20 clearance suggest that the potential relevance of this pathway may extend to other protein aggregation-associated neurodegenerative disorders, including ALS and frontotemporal dementia. Future studies will be needed to establish the efficacy, selectivity and physiological consequences of targeting this interaction in disease models.

Collectively, our findings establish the BRD2-LC3B nuclear axis as a previously unrecognized checkpoint linking nuclear protein sequestration to non-canonical LC3 lipidation and endolysosomal clearance. By demonstrating that BRD2 depletion enhances the clearance of distinct neurotoxic protein species and attenuates their associated cytotoxicity, this study expands the functional repertoire of BRD2 beyond its established transcriptional roles. This provides a foundation for exploring targeted strategies to restore cellular proteostasis in neurodegenerative diseases.

## Materials and Methods

### Ethics statement

All animal procedures were approved by the Institutional Animal Care and Use Committee of Rockefeller University (protocol no. 25045-H) and were performed in accordance with institutional and national guidelines. C57BL/6J mice (The Jackson Laboratory) were housed under a 12 h light/dark cycle with ad libitum access to food and water. Both male and female mice aged 6–12 weeks were used.

### Cell culture

HEK293T (ATCC, CRL-3216) and BV2 cells (from laboratory of Anne Schaefer at Friedman Brain Institute, Ichan School of Medicine at Mount Sinai, NY, USA) were maintained in DMEM (Gibco, 11995-065) supplemented with 10% fetal bovine serum (FBS; Corning, 35-010-CV, lot 12522001) and 1% penicillin-streptomycin (Gibco, 15140-122) at 37 °C in a humidified atmosphere containing 5% CO2. BV2 shRNA cells were maintained in DMEM supplemented with 10% tetracycline-free FBS (Takara, 631101, lot 251291503). Cell lines were periodically tested for mycoplasma contamination using MycoProb (Cat. no. CUL001B); all lines used were mycoplasma negative.

### Generation of BMDMs and primary microglia

Bone marrow-derived macrophages (BMDMs) were generated from the bone marrow of 6-12-week-old wild-type (WT) and Brd2-floxed (Brd2fl/fl) C57BL/6J mice (unpublished) as described. Briefly, bone marrow was flushed from femurs and tibias and differentiated for 7 days in DMEM/F12 containing 10% FBS and L929-conditioned medium. Primary microglia were isolated from postnatal days P5-P7 WT and Brd2fl/fl mice as described. WT and Brd2fl/fl BMDMs and primary microglia were treated with 1 µM Tat-Cre recombinase (Sigma-Aldrich, SCR508) for 24 h to delete the floxed Brd2 allele (deletion confirmed by PCR), and BRD2 protein depletion was confirmed by immunoblotting.

### Cell viability assay

Cell viability was assesses using the trypan blue exclusion assay. Cells were trypsinized and resuspended in culture medium to obtain a single-cell suspension. An aliquot of the cell suspension was mixed with an equal volume of 0.4% trypan blue solution (1:1, v/v). Viable (unstained) and non-viable (blue-stained) cells were counted, and cell viability was calculated as the percentage of viable cells relative to the total number of cells counted.

### Plasmids and transfection

MYC-LC3B, FLAG-BRD2, FLAG-BRD2 deletion/mutant constructs, FLAG-empty vector, and MYC-empty vector were generated in the pcDNA3.1 backbone (GenScript); all construct sequences and mutations are provided in Table 5. Plasmids were transfected into HEK293T and BV2 cells using Lipofectamine 3000 (Thermo Fisher Scientific, L3000015) according to the manufacturer’s instructions.

### Lentiviral shRNA and generation of stable cell lines

Lentiviral shRNA vectors were obtained from the Gene Editing and Screening Core Facility, Memorial Sloan Kettering Cancer Center (MSKCC). shRNAs were designed using the SplashRNA algorithm;^59^ target sequences are provided in Table 4. Doxycycline-inducible shRNA vectors targeting Brd2 (Tet-pLKO.1) and a non-targeting control (NT shRNA) were packaged into lentivirus using psPAX2 and pMD2.G packaging plasmids in HEK293T cells. BV2 cells were infected with NT shRNA or BRD2 shRNA lentivirus in medium containing polybrene (10 µg/ml) and incubated for 48-72 h. Infected cells were selected with puromycin (1 µg/ml for 7 days), and pooled stable cell populations were expanded. BRD2 depletion upon doxycycline treatment (0.5µg/ml) was confirmed by western blotting and RNA sequencing.

### Antibodies

For immunoblotting, primary antibodies were used at a 1:1,000 dilution in 5% BSA in TBST (Tris-buffered saline with 0.1% Tween 20) unless otherwise indicated: anti-BRD2 ( CST, #5848S; RRID:AB_10835146), anti-BRD2 (Abcam, ab139690; RRID:AB_2737409), anti-BRD3 (Active Motif, 61489; RRID:AB_2737028), anti-BRD3 (Abcam, ab50818; RRID:AB_868478), anti-BRD4 (Abcam, ab243862; RRID:AB_3096484), anti-BRD4 (Abcam, ab128874; RRID:AB_11145462), anti-LC3A/B (CST, #12741; RRID:AB_2617131), anti-LC3B (CST, #83506; RRID:AB_2800018), anti-LC3B (Abcam, ab192890; RRID:AB_2827794), anti-MYC-tag (Abcam, ab32; RRID:AB_303599), anti-MYC-tag (CST, #2278; RRID:AB_490778), anti-FLAG (Sigma-Aldrich, F1804; RRID:AB_10064523), anti-FLAG (CST, #14793; RRID:AB_2572291), anti-RAB5 (Abcam, ab218624; RRID:AB_2892717), anti-ATG16L1 (CST, #8089; RRID:AB_10950320), anti-GFP (CST, #2037; RRID:AB_1281301), anti-c-MYC (CST, #18583; RRID:AB_2895543), anti-Histone H3 (CST, #4499; RRID:AB_10544537), anti-GAPDH (CST, #8884; RRID:AB_11130239), anti-β-Actin (CST, #8457; RRID:AB_10950489), anti-phospho-p70 S6K (CST, #9205; RRID:AB_10078518), anti-p70 S6K (CST, #34475; RRID:AB_2943679), anti-FIP200 (CST, #12436; RRID:AB_2797913), anti-ULK1 (CST, #8054; RRID:AB_11178668), anti-RUBICON (CST, #8465; RRID:AB_10891617), anti-ATG5 (CST, #12994; RRID:AB_2630393), anti-MYC-tag, HRP-conjugated (CST, #14038; RRID:AB_2798372), anti-FLAG (Sigma-Aldrich, A8592; RRID:AB_439702), and anti-GFP (Abcam, ab290; RRID:AB_303395). For immunofluorescence, primary antibodies were used at a 1:50 dilution, Secondary antibodies were fluorophore-conjugated anti-rabbit IgG (Abcam, ab6702; RRID: AB_956012) and anti-mouse IgG (Abcam, ab190475; RRID: AB_2827162), used at a 1:200 dilution. HRP-conjugated secondary antibodies for immunoblotting were anti-rabbit IgG (Abcam, ab6741; RRID: AB_955424) and anti-mouse IgG (Abcam, ab131368; RRID: AB_2895114).

### Reagents

Bafilomycin A1 (Selleckchem, S1413; 100 nM for 2 h), doxycycline (Sigma-Aldrich, D9891), Tat-Cre recombinase (Sigma-Aldrich, SCR508), Torin1 (Tocris, 4247; 100 nM for 2 h), Aβ (1-42) (Anaspec, AS-2523142 and AS-20276), and Alexa Fluor 488-conjugated Aβ (1-42) (Anaspec, AS-60479-01 and AS-65627).

### Aβ (1-42) preparation and treatment

Lyophilized synthetic Aβ (1-42) (Anaspec, AS-20276, unconjugated) and Alexa Fluor 488-labeled Aβ (1-42) (Anaspec, AS-65627, HiLyte Fluor 488-labeled) were reconstituted in 1% ammonium hydroxide (50 µl per 0.1 mg labeled peptide; 80 µl per 1 mg unconjugated peptide) and diluted to [1 mg/ml] in sterile PBS. Aliquots were stored at -20 °C. Monomeric state used for Aβ clearance experiments. Cells were treated with 2 µM Aβ (1-42) for the indicated times.

### siRNA knockdown

To knock down endogenous gene expression, cells were treated with the following ON-TARGETplus SMARTpool siRNAs (Horizon Discovery/Dharmacon): mouse Brd2 (J-043404-05-08), Brd3 (J-063491-05-08), Brd4 (J-041493-05-08), Rubcn (J-172564-05-08), Ulk1 (J-040155-05-08), Rb1cc1/FIP200 (J-041191-09-12), Map1lc3b/LC3B (J-040989-09-12), Atg5 (J-049953-05-08), and Atg16l1 (J-051699-01-04), human Brd2 (L2-004935-01-005). As a negative control, an ON-TARGETplus non-targeting pool siRNA (D-001810-10-05) was used (Table 4). siRNAs were transfected using DharmaFECT 1 (Horizon Discovery/Dharmacon, T-2001-01) at a final concentration of 25 nM according to the manufacturer’s instructions, and cells were analyzed 48-72 h after transfection. Knockdown efficiency was confirmed by immunoblotting for each target.

### Immunofluorescence microscopy

Cells were seeded on µ-Slides (ibidi, cat. no. 10815) and cultured for 24 h. After the indicated treatments, cells were washed with imaging wash buffer (PBS with 0.05% Tween 20, 1 mM MgCl2, 1 mM CaCl2), fixed with 4% paraformaldehyde for 10 min at room temperature, permeabilized with 0.1% Triton X-100 for 10 min, and blocked with 1% BSA for 30 min. Cells were stained with primary antibodies overnight at 4 °C, followed by fluorophore-conjugated secondary antibodies and 4’,6-diamidino-2-phenylindole (DAPI) for nuclear staining. Samples were mounted in Prolong Diamond Antifade mountant (Invitrogen, P36965). Images were acquired on a Zeiss LSM 880 confocal microscope using a Plan-Apochromat 63×/1.40 NA oil objective. Single optical plane, and identical acquisition settings were used across compared conditions.

### Quantification of intracellular and extracellular Aβ (1-42) peptide

Intracellular and extracellular Aβ (1-42) peptide levels were quantified using a human enzyme-linked immunosorbent assay (ELISA) kit (Anaspec, AS-55552) according to the manufacturer’s instructions. Briefly, control and BRD2-depleted cells were treated with 2 µM Aβ (1-42) peptide for 4h, followed by four washes with phosphate buffered saline (PBS) to remove extracellular Aβ (1-42). Cells were then incubated in complete medium for an additional 2h in the presence or absence of 100 nM bafilomycin A1 to inhibit lysosomal degradation. Following incubation, culture supernatants were collected and cells were lysed in RIPA buffer. Aβ (1-42) concentration in both supernatant and cell lysates were determined using a standard curve generated from absorbance measurement at 450 nm with Spark multimode microplate reader (TECAN).

### Aβ (1-42) uptake quantification by image analysis

BV2 cells were transiently transfected with either control NT siRNA or BRD2-selective siRNA for 72 h, followed by treatment with Alexa Fluor 488-conjugated Aβ (1-42) (2 µM) for 4 h. Cells were then fixed with 4% paraformaldehyde and stained with DAPI and a BRD2-Alexa Fluor 647 antibody. Three-channel, 2D images were acquired on a Zeiss LSM 880 (AxioObserver) microscope with a Plan-Apochromat 63×/1.40 NA oil objective lens. Each image was 1024 × 1024 pixels in size with a lateral pixel size of 0.13 µm. For image processing, each .czi image was split into DAPI, Aβ (1-42), and BRD2 channels using Fiji v2.14.0/1.54f. For nuclei segmentation, a Gaussian filter with radius=1 pixel was applied to the DAPI channel, and images were processed in Cellpose v2.2.3 with the cyto2 model, diameter=60 pixels. The BRD2 channel image was used for whole-cell segmentation. Because BRD2 localizes primarily to the nucleus, which interfered with whole-cell segmentation, the nuclear BRD2 signal was removed using the nuclei ROIs generated earlier. A two-channel image (BRD2 without nuclear signal + DAPI) was generated and processed in Cellpose v2.2.3 with the cyto2 model and diameter=160 pixels to generate whole-cell ROIs. Each image was manually inspected, and ROIs of boundary cells that were only partially visible in the field were removed. Using these whole-cell ROIs, the total Aβ (1-42) intensity (integrated density) was measured in each cell using background-subtracted Aβ (1-42) images in Fiji. Except where mentioned, all image processing steps were performed using custom batch scripts in Fiji and Python scripts in Cellpose. Quantification was performed on cells from images per condition across independent experiments, and the analyst was blinded to condition. Total Aβ (1-42) per cell measurements were plotted, and statistical tests were performed using GraphPad Prism v11.

### Poly(proline-arginine) dipeptide repeats (PR20) uptake quantification by image analysis

SH-SY5Y cells were transiently transfected with either control NT siRNA or BRD2-selective siRNA for 72 h, followed by treatment with FLAG-tagged PR20 (20 µM) for 4 h. Cells were then fixed with 4% paraformaldehyde and stained with DAPI, FLAG-Alexa Fluor 488 antibody, and BRD2-Alexa Fluor 647 antibody. Three-channel, 2D images were acquired on a Zeiss LSM 880, AxioObserver microscope with a Plan-Apochromat 63x/1.40 NA oil objective lens. Each image was 1024x1024 pixels in size with a lateral pixel size of 0.13 μm. For image processing, each .czi image was split into DAPI, PR20 and BRD2 channels using Fiji v2.18.0/1.54p. For whole cell segmentation, each .czi image was converted to .tif in Fiji and processed in Cellpose v3.1.1.2 with the denoise_cyto3 model, diameter_dn = 15 pixels and diameter_cp = 160 pixels. Cells were segmented in the PR20 channel with the optional DAPI channel supplied for nuclei identification. The whole cell ROIs were manually inspected and corrected if under/over-segmentation was observed. The ROIs touching the image boundary were removed. Using these whole cells ROIs, the total PR20 and total BRD2 intensities (i.e. integrated density) were measured in each cell using background subtracted PR20 and BRD2 images in Fiji. Except where mentioned, all the above image processing steps were performed using custom batch scripts in Fiji and python scripts in Cellpose. Total PR20 and BRD2 per cell measurements were plotted, and statistical tests were performed using GraphPad Prism v11.

### RAB5-LC3B colocalization quantification

BV2 NT shRNA and BRD2 shRNA cells were treated with doxycycline (0.5 µg/ml) for 24 h, followed by incubation with Alexa Fluor 488-conjugated Aβ (1-42) (2 µM) for 4 h and subsequent treatment with bafilomycin A1 (100 nM for 2 h). Cells were fixed and stained for DAPI, Aβ (1-42)-Alexa Fluor 488, RAB5-Alexa Fluor 568, and LC3B-Alexa Fluor 647. Four-channel, 2D images were acquired on a Zeiss LSM 880 (Axio Observer) microscope with a Plan-Apochromat 63×/1.40 NA oil objective lens. Each image was 1024 × 1024 pixels in size with a lateral pixel size of 0.13 µm. For colocalization analysis, RAB5 and LC3B channels were extracted from each .czi image using Fiji v2.14.0/1.54f. RAB5 images were first thresholded using the Li method to generate cell masks defining the image regions in which colocalization was measured. The BIOP-JACoP v1.2.0 plugin in Fiji was used to calculate the thresholded Manders’ coefficients tM1 (% RAB5 colocalization with LC3B) and tM2 (% LC3B colocalization with RAB5) for each image; the BIOP-JACoP plugin applies Costes auto-thresholding to determine intensity thresholds for both channels during tM1/tM2 calculations. All image processing steps were performed using custom batch scripts in Fiji. Colocalization was quantified in cells from images per condition across independent experiments. The % colocalization values were plotted, and statistical tests were performed using GraphPad Prism v11.

For LC3 translocation analysis, DAPI, and LC3B channels were extracted from each .czi image using Fiji v2.14.0/1.54f. The background signal in all three channels was subtracted using a rolling ball radius of 60 pixels. These images were imported into QuPath v0.5.1. The BIOP Cellpose extension v0.9.3 (https://zenodo.org/records/13752036) utilizing a local Conda Cellpose v3.0.7 installation was used for the nuclear and whole cells segmentations. For nuclear segmentation, DAPI channel was used with model=nuclei, gaussian blur=5 and diameter=80 pixels. For whole cell segmentation, LC3B and DAPI channels were used with model=cyto2 and diameter=120 pixels. Nuclei and whole cell detections were combined to generated Cell objects using a “Detect nuclei and cell using

Cellpose.groovy” script, which comes with the BIOP Cellpose extension. For each cell, LC3 nucleus and cytoplasm fluorescence sum intensities were exported in a .tsv file and percentage cytoplasmic LC3 translocation was calculated as 100*LC3_cyto_ / (LC3_cyto_ + LC3_nucleus_). These values were plotted, and statistical tests were performed using GraphPad Prism v11.

### Isolation of nuclear fractions for immunoprecipitation (IP) assays

Cells were harvested by trypsinization and washed three times with ice-cold PBS (218 × g, 5 min, 4 °C). After the final PBS wash, cells were resuspended in 5 ml of Buffer A (10 mM HEPES pH 7.9, 10 mM KCl, 1.5 mM MgCl2, 0.5 mM dithiothreitol (DTT) and incubated on ice for 5 min. A small drop of the cell suspension was checked under a phase-contrast microscope (20× objective) to confirm that cells were swollen but not burst. The cell suspension was transferred to a pre-cooled 7 ml Dounce tissue homogenizer and homogenized 10 times using the tight pestle (A) while keeping the homogenizer on ice. Homogenized cells were centrifuged at 218 × g for 5 min at 4 °C. The pellet contains enriched, but not highly pure, nuclei. Nuclei were resuspended in 3 ml of S1 solution (0.25 M sucrose, 10 mM MgCl2), layered over 3 ml of S2 solution (0.35 M sucrose, 0.5 mM MgCl2), and centrifuged at 1,430 × g for 5 min at 4 °C. This step results in a cleaner nuclear pellet. Isolated nuclei were lysed in IP lysis buffer (composition below, see ’Immunoblotting and immunoprecipitation’) and incubated on a rotor for 15 min at 4 °C. Lysates were centrifuged at 13,000 × g for 20 min at 4 °C, and the supernatant was collected in fresh tubes for protein quantification, followed by immunoprecipitation and western blotting as described below.

### Isolation of cytoplasmic and nuclear fractions

Nuclear and cytoplasmic protein fractions were isolated using NE-PER Nuclear and Cytoplasmic Extraction Reagents (Thermo Fisher Scientific) according to the manufacturer’s instructions, with reagent volumes scaled for 1 × 10⁶ cells. Briefly, cells were harvested, washed with ice-cold phosphate-buffered saline (PBS), and pelleted by centrifugation at 500 × g for 2-3 min at 4 °C. Cell pellets were resuspended in 100 µl of ice-cold Cytoplasmic Extraction Reagent I (CER I) supplemented with protease inhibitors, vortexed for 15 s, and incubated on ice for 10 min. Subsequently, 5.5 µl of Cytoplasmic Extraction Reagent II (CER II) was added, followed by vortexing for 5 s and incubation on ice for 1 min. Samples were vortexed again for 5 s and centrifuged at 16,000 × g for 5 min at 4 °C. The supernatant containing the cytoplasmic fraction was collected, and the remaining nuclear pellet was resuspended in 50 µl of ice-cold Nuclear Extraction Reagent (NER) supplemented with protease inhibitors. Samples were vortexed for 15 s every 10 min during a 40-min incubation on ice, followed by centrifugation at 16,000 × g for 10 min at 4 °C. The resulting supernatant containing the nuclear protein fraction was collected. Both fractions were stored at -80 °C until further analysis. The purity of nuclear and cytoplasmic fractions was assessed by western blotting using histone H3 and GAPDH as nuclear and cytoplasmic markers, respectively.

### Immunoblotting and immunoprecipitation

Cells were lysed in RIPA buffer (25 mM Tris-HCl pH 7.6, 150 mM NaCl, 1% NP-40, 1% sodium deoxycholate, 0.1% SDS) with protease inhibitors (P8340, Sigma-Aldrich) and Halt phosphatase inhibitor cocktail (78420, Thermo Fisher Scientific). Protein concentrations of lysates were measured using a Spark multimode microplate reader (TECAN) with the Pierce BCA protein assay (23225, Thermo Fisher Scientific). Equal amounts of whole-cell lysates were resolved by SDS-PAGE (4-12% gradient) and transferred to PVDF membranes. Membranes were blocked with 5% BSA in TBST and probed with the indicated antibodies, followed by HRP-conjugated secondary antibodies and detection using SuperSignal West Dura Extended Duration Substrate (Thermo Fisher Scientific, 34076) and a Bio-Rad ChemiDoc Touch Imaging System. For co-immunoprecipitation (Co-IP), cells were lysed in IP lysis buffer (25 mM Tris-HCl pH 7.4, 100 mM NaCl, 1 mM EDTA, 1% NP-40, and 5% glycerol) with protease inhibitors (cOmplete Mini, EDTA-free Protease Inhibitor Cocktail, 11836170001, Sigma-Aldrich), Halt phosphatase inhibitor cocktail (78420, Thermo Fisher Scientific), and trichostatin A (TSA; T8552, Sigma-Aldrich; 10 µM). Protein concentrations were measured as described above. 1,000 µg of lysate was incubated with the indicated antibody (1-2 µg) overnight at 4 °C, followed by a 1 h incubation with Dynabeads Protein G (10004D, Invitrogen). Immunoprecipitates were washed five times with IP wash buffer (10 mM Tris-HCl pH 7.4, 150 mM NaCl, 1% Triton X-100, 1 mM EDTA, 1 mM EGTA, protease inhibitor), resolved by SDS-PAGE, and immunoblotted with the indicated antibodies. Quantification of immunoblot band intensity was performed with Image Lab software (Bio-Rad). Quantification graphs were generated using GraphPad Prism v11.

### Immunoprecipitation-mass spectrometry

FLAG-BRD2, FLAG-empty vector, MYC-LC3B, and MYC-empty vector were expressed in HEK293T cells, and nuclear lysates containing TSA (10 µM) were incubated overnight at 4 °C with anti-FLAG antibody (10 µg). Lysates were then incubated with Protein G beads for 1 h, at 4 °C. Proteins were eluted from the beads by on bead partial trypsinization. Supernatant removed and reduced with DTT, alkylated with iodoacetamide, and re-trypsinized overnight. Peptides were solid phase extracted and hereafter analyzed using a 70 min analytical gradient (12 cm column-emitter or a EasySprayer ES902 25cm heated column (C18 reversed phase). Eluting peptides were measured by mass spectrometry (Orbitrap Fusion Lumos or Ascend, Thermo Scientific) operated in high-resolution/high-mass-accuracy mode. Generated data were searched and processed using MaxQuant versions 2.4.2.0 or 2.6.6.0. Uniprots human db concatenated with common cell culture related contaminants was queried and reported using 1% peptide and proteins FDR’s. . For relative comparison between conditions, Label Free Quantitation (LFQ) intensities were used. In short: It was required that a protein must be measured in at least 2 of the 3 replicates for at least one condition. Missing values were imputed. Conditions compared using a permutation-based t-test (FDR of 0.05). A full list of identified proteins is provided in Table 1 (MYC-LC3B IP) and Table 2 (FLAG-BRD2 IP). The mass spectrometry proteomics data have been deposited to the ProteomeXchnage Consortium via the PRIDE partner repository with the dataset identifier PXD087498 and 10.6019/PXD087498.

### In vitro protein binding assay

Equimolar amounts (1 µM) of recombinant FLAG-BRD2 (GenScript; U6401135G0-4/P04KL001), recombinant FLAG-BRD2 ΔBD (GenScript; U239WSKJG0-4/P04KL001), and recombinant MYC-LC3B (GenScript; U6624VEBG0-4/P18LB001) were incubated in protein binding buffer (25 mM HEPES pH 7.5, 150 mM NaCl, 10% glycerol, 0.04% Triton X-100, 0.5 mM TCEP) for 1 h at room temperature, followed by immunoprecipitation and western blotting.

### Peptide competition assay

Peptides corresponding to the BRD2 IDR4 LC3B-binding motif and an acidic-residue substitutions mutant peptide were synthesized by GenScript and purified to >96% homogeneity by reverse-phase HPLC. Peptide concentrations were determined by A205 absorbance. Peptides were reconstituted in H2O.

Recombinant BRD2 (1 µM) and LC3B (1 µM) were co-incubated with increasing concentrations of wild-type or acidic-residue substitutions peptide ([1- and 10-]fold molar excess relative to BRD2) for 1 h at room temperature in binding buffer containing 25 mM HEPES (pH 7.5), 150 mM NaCl, 0.04% Triton X-100 and 0.5 mM TCEP.

FLAG-BRD2-containing complexes were immunoprecipitated using anti-BRD2 antibody (CST #5848S) and Dynabeads Protein G (Invitrogen, 10004D) for 2 h, at 4°C. Beads were washed five times with IP wash buffer supplemented with the corresponding peptide at its respective incubation concentration. Bound proteins were eluted in SDS sample buffer and analyzed by immunoblotting using anti-LC3B and anti-BRD2 antibodies. The amount of co-precipitated LC3B was normalized to the immunoprecipitated BRD2 signal and expressed relative to the vehicle-treated control. Experiments were performed independently at least 3 times with similar results.

### Auxin-inducible degron (AID) cell lines

Cell lines were received from Ali Shilatifard laboratory at Northwestern University Feinberg School of Medicine, 303 E. Superior St., Chicago, IL 60611, USA. Cells were treated with auxin (IAA, #ab146403), 500µM, 2h; confirmation of acute degradation by immunoblotting.

### AlphaFold-based structural modeling

Structural modeling of the BRD2 IDR4-LC3B complex was performed using AlphaFold-Multimer (AlphaFold 3) with the human BRD2 IDR4 sequence (residues 555-632) and human LC3B as input sequences. Models were visualized using UCSF ChimeraX 1.11rc202511270036.

### RNA sequencing and transcriptomic analysis

NT shRNA and BRD2 shRNA BV2 cells were treated with 0.5 µg/ml doxycycline for 24 h, and total RNA was extracted using the RNeasy Mini Kit (QIAGEN, 74106) according to the manufacturer’s instructions. RNA integrity was assessed using an Agilent 2100 Bioanalyzer, and samples with RIN > 9 were used for library preparation. Libraries were prepared using the TruSeq RNA Library Preparation Kit v2 (Illumina, RS-122-2001/2002) with poly(A) selection; TruSeq RNA v2 uses oligo-dT capture and paired-end non-stranded sequencing (2 × 150 bp) reads; 20 million reads per sample) was performed on an Illumina NovaSeq Xplus by GENEWIZ (Azenta Life Sciences). Sequencing data from three biological replicates per condition (n=3 NT shRNA and n=3 BRD2 shRNA, both under doxycycline treatment) were processed using the nf-core/rnaseq pipeline (v3.14.0) implemented in Nextflow (v24.04.2). Reads were subjected to quality control with FastQC and aggregated with MultiQC, aligned to the mouse reference genome GRCm39 using STAR, and quantified at the gene level using Salmon against GENCODE release M35 basic gene annotations (STAR-Salmon workflow). Technical replicate libraries were collapsed by summing raw gene counts before differential expression analysis, such that the three biological replicates per condition were used as independent samples. Differential gene expression analysis (BRD2 shRNA versus NT shRNA) was performed using the nf-core/differential abundance pipeline (v1.4.0) with DESeq2; genes with adjusted P < 0.05 and log2 fold change > 1. All workflows were executed using Singularity containers to ensure software version reproducibility. Visualization was done using R. RNA-seq data are deposited in the Gene Expression Omnibus under accession (GSE359006).

## Quantification and statistical analysis

GraphPad Prism v11 was used for all statistical analyses. Data are presented as mean ± SEM from at least three independent experiments. Normality of data distribution was assessed using [Shapiro-Wilk test]. For normally distributed data, differences between two groups were assessed using a two-tailed unpaired Student’s t test, and multiple groups were compared by one-way or two-way ANOVA followed by [Tukey’s] post hoc test as appropriate. For non-normally distributed data, the Mann-Whitney U test was used. P < 0.05 was considered statistically significant: *P < 0.05, **P < 0.01, ***P < 0.001, ****P < 0.0001. Exact sample sizes, replicate definitions, and statistical tests for each experiment are provided in the Fig. legends.

## Data and code availability

RNA-seq data deposited in GEO/SRA (GSE359006); mass spectrometry data deposited in ProteomeXchange/PRIDE (PXD087498); custom Fiji and Python batch image-analysis scripts available at https://github.com/ImageAnalysis-RockefellerUniversity/Singh_et_al_Amyloid-beta_clearance.

## Acknowledgement

We would like to acknowledge Brian Chait at Rockefeller University for insightful discussion related to native protein mass and its abundance in cell. Guido Kroemer for providing GFP-LC3B U2OS cells. We are thankful to all Tarakhovsky and Schaefer lab members for insightful discussion of the study. We acknowledge support from the National Institute of Health through the National Institute of Aging (R01AG072489) and the National Institute of Neurological Disorders and Stroke (RF1NS106721), as well as institutional funding from the Stavros Niarchos Foundation through The Rockefeller University. This finding supported research conducted in the Tarakhovsky laboratory. V.P.S. is supported by the Arnold and Mabel Beckman Foundation (AWD00000407).

## Author contributions

V.S. and A.T. conceived of the project. V.S. designed and performed the experiments. U.S. assisted with additional experiments. V.P.S. performed the image-based quantification analyses. H.M. performed mass-spectrometry analysis. S.R. performed the RNA-seq bioinformatic analysis. M.B. assisted with the in vitro protein binding assays. J.M.C. and A.S. designed the primary microglia experiments, and J.M.C. assisted primary microglia isolation and associated experiments. B.Z., and A.S. designed the DLD1-BRD2/3/4-AID experiments and B.Z. generated and characterized the DLD1-BRD2/3/4-AID cell lines. V.S. and A.T. wrote the manuscript.

